# Electromagnetic field exposure accelerates the loss of *Legionella pneumophila* culturability and alters cellular physiology during hot-water recirculation

**DOI:** 10.64898/2026.12.21.775241

**Authors:** Lisa-May Alvarez, Kelly Goldlust, Meriem Ghanem-Debbache, Nathalie Baïlo, Claudine Baraquet, Anne-Véronique Davin-Régli, Patricia Doublet, Valéry Bacchialoni, Maëlle Molmeret, Elisabeth Kay

## Abstract

The persistence of *Legionella pneumophila* in engineered water systems and its ability to withstand environmental stresses limit the effectiveness of conventional disinfection strategies. Electromagnetic water treatment has been proposed as a non-chemical approach to microbial control, yet its effects on *L. pneumophila* have never been experimentally investigated. Here, we examined the effects of repeated exposure to low-intensity electromagnetic fields (EMF) on the culturability, physiology and intracellular fate of planktonic *L. pneumophila* using a laboratory-scale hot-water recirculation system. EMF exposure reduced culturability at 37°C, 50°C, and 55 °C. At 50 °C, culturable counts fell below the detection limit after 2000 circulation cycles with EMF exposure, whereas heating alone only partially reduced culturability over the same period. Although flow cytometry indicated partial retention of membrane integrity, membrane potential, and esterase activity, EMF-exposed cells did not recover culturability in nutrient-rich medium or following interaction with amoebae. Amoebae internalized fewer EMF-exposed bacteria, and those that were internalized failed to establish a *Legionella*-containing vacuole (LCV) and replicate intracellularly. Fluorescence microscopy revealed substantial changes in nucleoid organization, and total RNA profiling showed extensive degradation of rRNA species, both of which may compromise bacterial recovery. Beyond accelerating the loss of culturability, EMF exposure thus compromises biological functions involved in *L. pneumophila* persistence and proliferation under the conditions tested, suggesting that the bacteria are likely undergoing cell death. These findings support further evaluation of electromagnetic water treatment as a complement to thermal control of *Legionella* in building hot-water systems.

## 1. Introduction

*Legionella* spp. are ubiquitous Gram-negative bacteria commonly found in natural freshwater environments and frequently detected in engineered water systems, including cooling towers, drinking water installations, and hot-water distribution networks (Fields *et al*., 2002; Fliermans, 1996). Among about 70 described species, *Legionella pneumophila*, serogroup 1, accounts for the vast majority of Legionnaires’ disease cases, a severe form of pneumonia that predominantly affects older and/or immunocompromised individuals (Fields *et al*., 2002; Gabrielli *et al*., 2026; Sylvestre *et al*., 2025). Human infection occurs through the inhalation of contaminated aerosols, making anthropogenic water systems a critical interface for disease transmission and a major focus of public health surveillance (Fields *et al*., 2002; Whiley *et al*., 2014).

In engineered water systems, *Legionella* can occur as free-living planktonic cells in circulating water or within biofilms formed on pipe surfaces. Biofilms play an important role in bacterial persistence by providing protective microbial habitats and facilitating interactions with other microorganisms (Abdel-Nour *et al*., 2013; Cavallaro *et al*., 2022; Declerck, 2010; Wingender & Flemming, 2011). Among these, free-living amoebae (FLA), serve as natural hosts and reservoirs for *Legionella spp.* (Greub & Raoult, 2004; Molmeret *et al*., 2005; Rowbotham, 1980). Following phagocytosis, *Legionella* can evade intracellular degradation by establishing a specialized replication compartment, the *Legionella*-containing vacuole (LCV), which avoids endosomal maturation and recruits endoplasmic reticulum (ER)-derived membranes to support bacterial replication (Hubber & Roy, 2010; Isberg *et al*., 2009; Segal & Shuman, 1999; Vogel *et al*., 1998). Bacteria are then released into the surrounding water, where they can circulate as planktonic cells, colonize biofilms, or infect new protozoan hosts.

In addition, the persistence and proliferation of *L. pneumophila* are strongly influenced by physicochemical and hydraulic conditions within water distribution networks. Regarding temperature, *Legionella* can proliferate under permissive conditions, typically between 25 °C and 45 °C, while maintaining hot-water temperatures above 50 °C is commonly recommended to limit bacterial growth (Van Kenhove *et al*., 2019). However, heat losses, thermal stratification in storage tanks, and imbalances in recirculation can generate substantial temperature gradients, creating localized conditions favorable to *Legionella* proliferation (Bédard *et al*., 2021; Hammes *et al*., 2025; Rhoads *et al*., 2016). Water stagnation and the accumulation of scale and deposits can further promote biofilm development and bacterial persistence (Abu Khweek & Amer, 2018; Buse *et al*., 2012; Rhoads *et al*., 2015).

To mitigate the health risks associated with *Legionella*, control strategies in building water systems combine preventive and corrective measures. Preventive approaches include maintaining appropriate hot-water temperatures and applying chemical disinfectants, most commonly free chlorine or monochloramine, whereas corrective interventions may involve thermal or chemical shock treatments when contamination is detected (Kim *et al*., 2002; Sciuto *et al*., 2021; J. T. Walker & McDermott, 2021). Although these strategies can effectively reduce *Legionella* contamination, bacterial recolonization is frequently reported following disinfection (Buse *et al*., 2012; Taylor *et al*., 2009). This persistence is partly attributed to the protection provided by biofilms and free-living amoebae, including resistant amoebal cysts, which can limit bacterial exposure to thermal and chemical treatments (Donlan *et al*., 2005; Loret & Greub, 2010; Shaheen & Ashbolt, 2018; Thomas *et al*., 2004). Chemical disinfection also presents additional limitations, including potential impacts on pipe materials and the formation of disinfection by-products (DBPs), some of which are associated with adverse health effects and are subject to regulatory limits (Forster *et al*., 2025; Sciuto *et al*., 2021).

Environmental stresses and disinfection treatments can also induce a viable but nonculturable (VBNC) state. Exposure to nutrient limitation, elevated temperatures, oxidative stress, or disinfectants may cause *L. pneumophila* to lose its ability to form colonies on standard culture media while retaining features associated with viability, such as membrane integrity and residual metabolic activity (Hussong *et al*., 1987; Kirschner, 2016). Importantly, VBNC *L. pneumophila* can regain culturability, particularly following interactions with amoebal hosts (Al-Bana *et al*., 2014; Ducret *et al*., 2014; Epalle *et al*., 2015; Steinert *et al*., 1997). Consequently, reliance on culturability alone may underestimate the persistence of *Legionella* populations and complicate microbiological monitoring and risk assessment in engineered water systems (Ducret *et al*., 2014; Kirschner, 2016; Mustapha *et al*., 2015).

These limitations have stimulated interest in alternative, non-chemical approaches for controlling microbial contamination in water distribution systems. Among these, non-chemical devices (NCDs) encompass a heterogeneous group of technologies, including magnetic, electromagnetic, electrostatic, and ultrasonic systems (Duda *et al*., 2011; Huchler, 2006; Piyadasa *et al*., 2018). In electromagnetic field (EMF)-based systems, water flows through a pipe section exposed to static or time-varying fields generated by permanent magnets or energized coils, without direct electrical contact with the water. Initially developed and commercialized for the control of mineral scaling in plumbing installations, these devices have also attracted interest due to their potential effects on microbial populations. Several studies have reported changes in biofilm formation, biomass, or bacterial community composition following EMF exposure, although results remain inconsistent across experimental systems (Gosselin *et al*., 2018; Mateus-Vargas *et al*., 2019; Mercier *et al*., 2016; Merlin *et al*., 2015; Xiao *et al*., 2020). Similarly, studies on planktonic bacteria have reported variable effects on bacterial growth, culturability, and cellular physiology, but these studies have predominantly been conducted in nutrient-rich media under static exposure conditions (Beretta *et al*., 2019; Cellini *et al*., 2008; Huwiler *et al*., 2012; Inhan-Garip *et al*., 2011; Nascimento *et al*., 2003; Oncul *et al*., 2016; Strasák *et al*., 2002). Studies examining bacteria circulating through an EMF exposure zone under dynamic hydraulic conditions remain comparatively scarce (Alvarez *et al*., 2006; Piyadasa *et al*., 2018; Rodriguez Justo *et al*., 2006). In particular, the effects of EMF-based treatments on planktonic *L. pneumophila*, including their consequences for bacterial viability and subsequent interactions with amoebal hosts, remain largely unexplored.

To address this knowledge gap, we have investigated the effects of low-intensity, low-frequency electromagnetic fields on planktonic *L. pneumophila* serogroup 1 (Lp1) using a laboratory-scale hot-water recirculation system designed to mimic premise plumbing conditions. We have evaluated the effects of EMF exposure on bacterial culturability at different temperatures and after different numbers of circulation cycles. Beyond culturability, we have investigated the physiological state of EMF-exposed bacteria, their ability to regain culturability under permissive conditions and establish a replicative niche within amoebal hosts, as well as the cellular and molecular alterations associated with EMF exposure.

## 2. Methods

### 2.1. Bacterial strains and amoeba culture conditions

*Legionella pneumophila* strains Lens and Paris and an isogenic Paris Δ*dotA* mutant were used. For fluorescence-based infection assays, strains carrying plasmid p3041 encoding mCherry and conferring gentamicin resistance were used (Allombert *et al*., 2014; Hervet *et al*., 2011). Strains were grown at 37 °C on charcoal yeast extract (CYE) agar supplemented with L-cysteine and ferric nitrate for approximately 3 days or in ACES-buffered yeast extract (AYE) liquid medium. Gentamicin (5 µg/mL) was added when required.

*Acanthamoeba polyphaga* Linc AP-1 trophozoites were maintained axenically in proteose peptone-yeast extract-glucose (PYG) medium at 30 °C in T75 flasks. Calnexin-GFP-expressing *Dictyostelium discoideum* DBS0236184 [(act15)*cnxA*::GFP] (Müller-Taubenberger *et al*., 2001) was grown in HL5c medium (pH 6.5) at 22-25 °C, supplemented with G418 (20 µg/mL) when required. Amoebae were subcultured twice weekly.

### 2.2. Construction of the HU-sfGFP reporter strain

The *L. pneumophila* Paris strain carrying a translational fusion of the nucleoid-associated protein HU and the superfolder green fluorescent protein (sfGFP) was generated by a two-step homologous recombination strategy, as previously described (Pillon *et al*., 2024). The construct was inserted into a noncoding region immediately downstream of the arginine tRNA gene *lppt32*. First, the counterselectable *mazF-kan* cassette, amplified from plasmid pGEM-*mazF-kan*, was integrated at the target site to generate the intermediate strain *lppt32*::*mazF-kan*. Integration at the intended locus was confirmed by PCR. Next, the *mazF-kan* cassette was replaced with the HU-sfGFP translational fusion The construct comprised the *hubB* coding sequence under the control of its native promoter, fused in frame to a linker-sfGFP fragment derived from plasmid pASG-5 (Godeux *et al*., 2018). The primers used in this study are listed in **Supplementary Table S1**. Correct chromosomal integration of the HU-sfGFP construct was confirmed by PCR and sequencing.

### 2.3. Experimental recirculation system and EMF exposure

The experimental setup consisted of a closed recirculation loop (approximately 5 m in length, 100 mL working volume) comprising silicone tubing (6 mm inner diameter) and two 30 cm copper pipe sections (12 mm inner diameter) separated by 80 cm of silicone tubing. Each copper section was surrounded by a solenoid coil connected to an electromagnetic field (EMF) device supplied by Acquasolutions, generating low-intensity (µT range), pulsed unidirectional fields with square-wave-like magnetic pulses (approximately 1 Hz-3 kHz, according to the manufacturer’s specifications).

Unless otherwise specified, bacteria were harvested from 24-h BCYE subcultures and resuspended in filter-sterilized evian® Natural Spring Water. Suspensions were adjusted by OD₆₀₀ to approximately 10⁸ CFU/mL in a final volume of 100 mL.

Circulation was driven by a peristaltic pump (DOSE IT P910, INTEGRA Biosciences) at 800 mL/min (mean flow velocity of 0.5 m/s). Temperature was maintained at 37 °C, 50 °C or 55 °C by immersing 1 m of silicone tubing downstream of the exposure sections in a thermostatically controlled water bath (SUB14, Grant Instruments).

One passage corresponded to a complete turnover of the circulating volume. After 0, 200, 400, 800, 1400 and 2000 passages, the entire suspension was recovered, an aliquot was collected for enumeration, and the remaining volume was immediately reinjected. Ten-fold serial dilutions were prepared in 96-well plates, and aliquots (20 µL) of each dilution were spotted onto BCYE agar for colony counting. EMF and no-EMF conditions were tested in three independent experiments using the same circuit with energized or non-energized coils, respectively.

Conductivity and temperature were measured using a HI98312 conductivity meter (Hanna Instruments), and pH was determined using a calibrated pH meter. Copper concentrations were determined by an accredited external laboratory.

### 2.4. Assessment of bacterial viability

Membrane permeability, membrane potential and esterase activity were assessed by flow cytometry. Untreated bacteria served as positive controls, while heat-killed (95 °C, 10 min, followed by 10 min on ice) and CCCP-treated bacteria (25 µM) served as assay-specific negative controls.

Membrane permeability was assessed using the LIVE/DEAD BacLight bacterial viability kit (Molecular Probes, Life Technologies). Bacterial suspensions were stained with (PI, 20 mM) and SYTO 9 (3.34 mM) for 15 min at room temperature in the dark. Live, heat-killed and mixed (1:1) populations were used to define the gates.

For membrane potential measurements, bacteria were treated with 10 mM EDTA for 5 min at room temperature (Hudson *et al*., 2020), centrifuged (5,000 × g, 5 min), resuspended in 1 mL of PBS and stained with DiOC₂(3) according to the BacLight Bacterial Membrane Potential Kit instructions (Molecular Probes, Thermo Fisher Scientific). Membrane potential was assessed from the red-to-green fluorescence intensity ratio (Novo *et al*., 1999).

Esterase activity was assessed using 5(6)-carboxyfluorescein diacetate (CFDA; Invitrogen, Thermo Fisher Scientific, C195), following a protocol adapted from Hoefel et al. (2003), Wang et al. (2010) and Fröhling and Schlüter (2015). Bacterial suspensions (500 µL) were mixed with 25 µL of 10 mM EDTA (0.5 mM final concentration) and 2.5 µL of 10 mM CFDA in DMSO, incubated at 35 °C for 30 min in the dark and immediately analyzed.

Samples were analyzed in triplicate using a BD Accuri C6 Plus flow cytometer (BD Biosciences, San Jose, CA, USA; 488-nm, 50-mW laser). Gates were established using unstained controls and reference populations. Membrane permeability was assessed from the proportions of bacteria with intact, damaged or permeabilized membranes (P1, P2 and P3, respectively). Membrane potential (red-to-green fluorescence ratio) and esterase-associated fluorescence were normalized to untreated bacteria.

### 2.5. Recovery of growth in liquid medium

Following circulation with or without EMF exposure, 100 µL of bacterial suspension was mixed with 100 µL of 2× AYE medium in microplate wells. Growth kinetics were monitored using a Tecan microplate reader. Untreated bacterial suspensions ranging from 10⁷ to 10¹ CFU/mL were used as reference populations.

### 2.6. Amoeba infection assays

#### 2.6.1. Intracellular replication and recovery of culturability

*A. polyphaga* trophozoites were allowed to adhere for 3 h at 30 °C. in black, clear-bottom 96-well plates (10⁵ cells/well) in Page’s amoeba saline (PAS) and mCherry-expressing *L. pneumophila* recovered after 2000 passages (4 h 10 min) with or without EMF exposure, were resuspended in PAS and used to infect amoebae at multiplicities of infection (MOIs) of 1, 10 and 100. Untreated wild type Paris strain and the Δ*dotA* mutant served as controls. After infection synchronization by centrifugation (2000 rpm, 10 min), bacterial replication was monitored for 9 days by measuring fluorescence with a Tecan microplate reader. Culturable bacteria in the supernatant were enumerated on BCYE agar at days 0, 3, 6 and 9. All conditions were tested in triplicate.

#### 2.6.2. Bacterial uptake

*A. polyphaga* (10⁵ cells/mL) and *D. discoideum* (5 × 10⁵ cells/mL) were allowed to adhere in PAS and MB medium for 3 and 24 h, respectively, before infection with mCherry-expressing bacteria at an MOI of 10. After 30 min at 30 °C (*A. polyphaga*) or 25 °C (*D. discoideum*), cells were washed three times with PBS, detached by pipetting, stained with Fixable Viability Stain (FVS) for 15 min at room temperature, centrifuged, fixed in 4% paraformaldehyde (PFA) for 30 min and stored at 4 °C. The proportion of viable amoebae containing mCherry-positive bacteria was determined by flow cytometry using a BD Fortessa. Gating was established using uninfected and infected amoebae, each with and without FVS staining.

#### 2.6.3. Endoplasmic reticulum recruitment to the LCV

Endoplasmic reticulum recruitment to *Legionella*-containing vacuoles (LCVs) was assessed by confocal microscopy in calnexin-GFP-expressing *Dictyostelium discoideum* cells infected with mCherry-expressing *Legionella pneumophila*, as previously described (Andréa *et al*., 2026). Recruitment was quantified as the proportion of intracellular bacteria associated with calnexin–GFP-positive LCVs.

### 2.7. Scanning electron microscopy

Bacteria were fixed in 4% PFA, washed three times with PBS and filtered through polycarbonate membranes (Nuclepore, 0.2 µm pore size). Samples were fixed in 2% glutaraldehyde (1 h, room temperature) and post-fixed in 1% osmium tetroxide (1 h, dark), both in 0.1 M sodium cacodylate buffer. After three washes in ultrapure distilled water (10 min each), samples were dehydrated through graded ethanol concentrations (30%, 50%, 70% and 90%; 10 min each), followed by three absolute ethanol baths (10, 15 and 20 min). Following CO₂ critical-point drying (Leica EM CPD300; slow CO₂ introduction, 14 exchange cycles), membranes were mounted on aluminum stubs using conductive carbon tape, sputter-coated with copper and examined using a MERLIN Compact scanning electron microscope (ZEISS) at 5 kV.

### 2.8. Fluorescence microscopy and nucleoid organization

Following circulation or static incubation at 37 °C for 4 h 10 min,with or without ofloxacin (1 mg/mL), suspensions were adjusted to approximately 10⁷ cells/mL, fixed in 4% PFA, washed once with PBS and stored at 4 °C when needed. For DNA visualization, fixed cells were stained with DAPI (1×, 30 min at room temperature), washed three times with PBS and aliquots (10 µL) were mounted on 1% agarose pads prepared in PBS (Lesterlin & Duabrry, 2016). Images were acquired with a Nikon Eclipse Ti2-E microscope equipped with a 100×/1.45 NA oil-immersion Plan Apo Lambda objective, an ORCA-Fusion CMOS camera (Hamamatsu) and NIS-Elements software. Fluorescence excitation was provided by a Spectra X LED light source (50% power; 488 nm for GFP and 405 nm for DAPI). Phase-contrast, GFP and DAPI images were acquired with 50 ms exposure times. Additional imaging, including temperature and ofloxacin controls, was performed using an EVOS M7000 microscope (Thermo Fisher Scientific) equipped with a 60× oil-immersion objective.

Images were analyzed in Fiji using MicrobeJ plugin (Ducret *et al*., 2016). Cell outlines and HU-sfGFP foci were detected automatically and verified manually. HU-sfGFP foci, cell dimensions (length and width), and total HU-sfGFP fluorescence intensity were quantified in approximately 500 cells per condition in each of three independent experiments. The area occupied by HU-sfGFP fluorescence was measured using MicrobeJ and the Fiji ROI Manager and expressed as a percentage of the total cell area (Thompson *et al*., 2022). This analysis was performed on 45 cells per condition in each of the three independent experiments.

### 2.9. RNA extraction and analysis

Bacterial suspensions (30 mL) were centrifuged (5,000 × g, 5 min), and pellets corresponding to approximately 10⁹ bacteria were resuspended in 100 µL of RNAsnap reagent and incubated at 95 °C for 7 min (Stead et al., 2012). Total RNA was extracted using 1 mL of TRI Reagent and acid guanidinium thiocyanate-phenol-chloroform extraction (Chomczynski and Sacchi, 1987), precipitated with isopropanol, washed with 75% ethanol, air-dried and resuspended in RNase-free water.

RNA concentrations were measured by NanoDrop, and yields were normalized to the initial suspension volume. Equal volumes of RNA extract (15 µL) were separated on 1% ethidium bromide-stained agarose gels alongside a 1 kb DNA ladder. Gels were imaged with a GelDoc system, and 16S and 23S rRNA band intensities were quantified in ImageJ.

### 2.10. Statistical analysis

Statistical analyses were performed using GraphPad Prism version 8.0.2 (GraphPad Software, San Diego, CA, USA). Unless otherwise indicated, data are presented as means ± standard deviations (SD) from three independent experiments. Statistical tests are specified in the corresponding figure legends. Differences were considered statistically significant at *p* < 0.05.

## 3. Results

### 3.1. Cumulative EMF exposure under dynamic flow reduces *Legionella pneumophila* culturability

To assess the effects of electromagnetic fields (EMF) on planktonic *L. pneumophila* under conditions relevant to hot-water distribution systems, we developed a laboratory-scale recirculation system operating at a flow velocity comparable to that encountered in real-world hot-water distribution networks. The system consisted of a closed-loop circuit incorporating copper pipe sections surrounded by solenoid coils (**Figure 1A**). Bacterial suspensions were continuously circulated through the system, resulting in repeated passage through the EMF exposure zone. EMF exposure was expressed as the cumulative number of passages through this zone, with each passage corresponding to one exposure cycle. Experiments were performed at 37 °C, 50 °C, and 55 °C, representing a temperature permissive for *L. pneumophila* growth (37 °C) and increasingly restrictive thermal conditions relevant to hot-water systems (50 and 55 °C). Bacterial culturability was assessed by colony-forming unit (CFU) enumeration after 400, 800, 1400, and 2000 exposure cycles.

**Figure 1.**
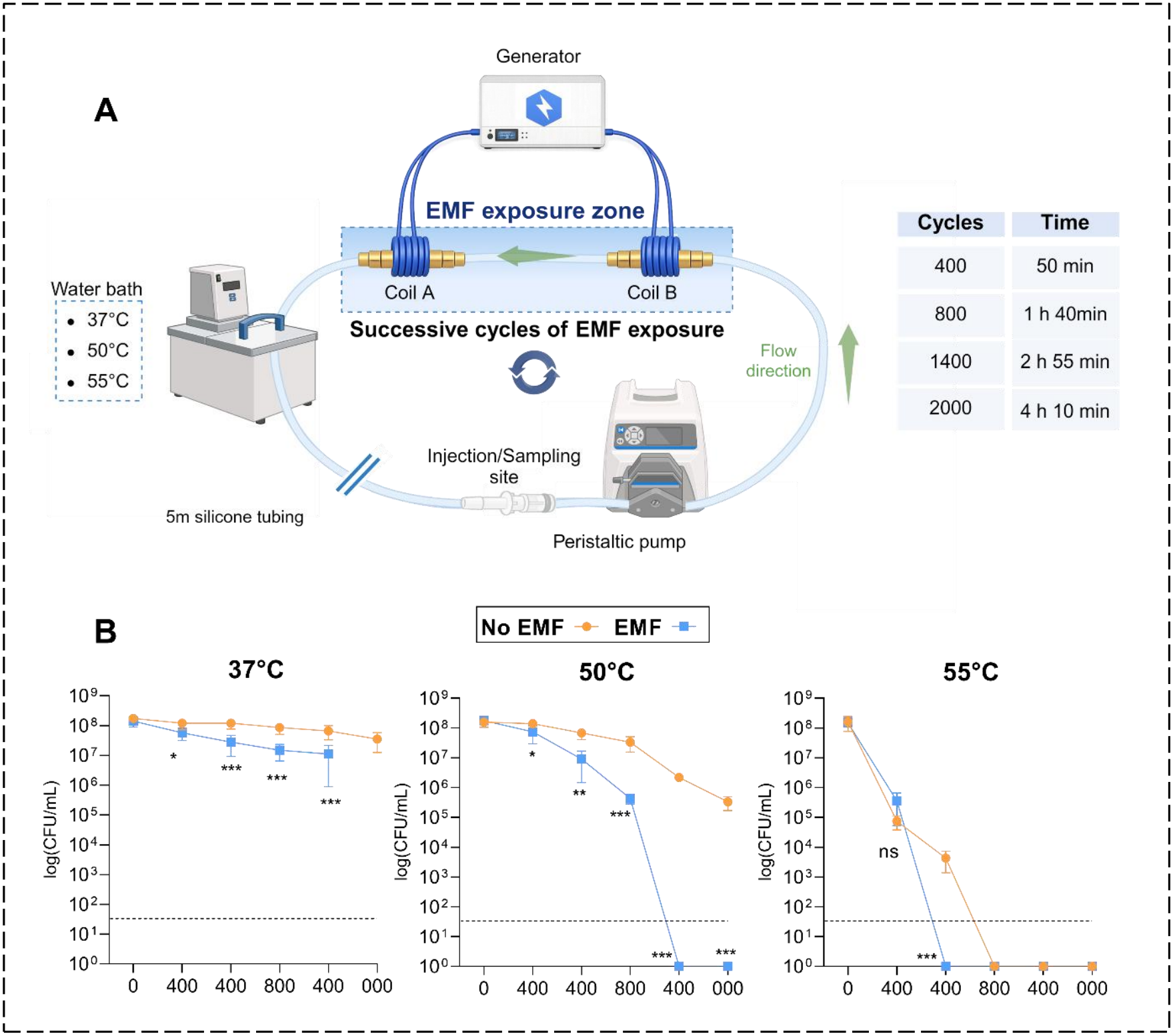
Repeated EMF exposure induces temperature-dependent loss of cultivability *of Legionella pneumophila* in a recirculating hot water system. (A) Schematic of the laboratory hot-water recirculation system used for EMF exposure. The closed loop includes a peristaltic pump, a thermostatically controlled water bath, and a defined EMF exposure zone consisting of two solenoid coils wrapped around removable copper pipe segments. The EMF generator delivers low-intensity, pulsed electromagnetic fields to the coils. Bacterial suspensions circulate continuously through the loop, undergoing n successive cycles through the EMF exposure zone. (B) Bacterial cultivability as a function of the number of EMF exposure cycles at 37 °C, 50 °C, and 55 °C. Cultivability is expressed as log(CFU/mL). Conditions with EMF exposure (blue) and without EMF (orange, control) are shown. The dashed line indicates the limit of detection. Data represent means ± SD from three independent experiments. Statistical significance between conditions is indicated as p < 0.05 (*), p < 0.01 (**), p < 0.001 (***), and ns (not significant).

At 37 °C, *L. pneumophila* culturability remained stable in the absence of EMF, whereas EMF exposure induced a significant reduction of approximately 1 log after 2000 cycles (**Figure 1B**). At 50 °C, culturability progressively decreased even without EMF, with an approximately 2-log reduction after 2000 cycles. However, EMF exposure markedly accelerated this decline, with CFU counts falling below the detection limit (50 CFU/L) after 2000 cycles. At 55 °C, thermal exposure alone caused a rapid loss of culturability with CFU counts falling below the detection limit after approximately 1400 cycles. EMF exposure further accelerated this process, with CFU counts becoming undetectable after only 800 cycles (**Figure 1B**). Overall, EMF exposure reduced *L. pneumophila* culturability at all three temperatures, with a particularly pronounced effect at 50°C, where the impact of EMF was clearly distinguishable from that of thermal exposure alone. To evaluate the potential impact of hydrodynamic stresses associated with water circulation, bacterial culturability was compared under static and circulating conditions in the absence of EMF. Circulation alone caused a slight decrease in culturability relative to static incubation, but this effect was negligible compared with that observed under EMF exposure (**Supplementary Figure S1A**).

Furthermore, to determine whether these effects could be attributed to indirect changes in water properties, we monitored temperature, pH, conductivity, and copper concentrations during circulation. EMF exposure did not affect water temperature but was associated with a slight increase in pH and a decrease in conductivity (**Supplementary Figure S1B**). Copper concentrations increased during circulation, consistent with copper release from the metallic pipe sections, although this increase was comparable in the presence and absence of EMF. To rule out an effect of copper release, copper susceptibility assays confirmed that *L. pneumophila* growth was unaffected at the concentrations measured in the recirculation system (**Supplementary Figure S1C**). Finally, to assess the potential combined effects of these physicochemical changes, *L. pneumophila* was incubated in water previously exposed to EMF for 2000 cycles at 37 °C or 50 °C, for durations equivalent to those of the recirculation experiments. Culturability remained unchanged compared with the corresponding controls, indicating that EMF-induced alterations in water properties could not account for the observed loss of culturability (**Supplementary Figure S1D**).

Together, these results demonstrate that the marked loss of *L. pneumophila* culturability results from the combined effects of temperature and cumulative EMF exposure, rather than copper release, changes in water physicochemical properties, or hydrodynamic stresses associated with the experimental recirculation system.

### 3.2. EMF-induced loss of culturability is associated with progressive physiological alterations

To determine whether EMF-induced loss of culturability was associated with bacterial cell lysis or morphological alterations, we first examined *L. pneumophila* cells by flow cytometry and scanning electron microscopy (SEM). Analysis of FSC/SSC (forward and side scatter) profiles revealed no major changes in cell size or granularity and no apparent accumulation of cellular debris after 2000 exposure cycles (**Figure 2A**). Consistently, SEM observations showed that EMF-exposed bacteria retained overall their morphology, with no obvious signs of cell lysis or major morphological alterations (**Figure 2B**).

**Figure 2.**
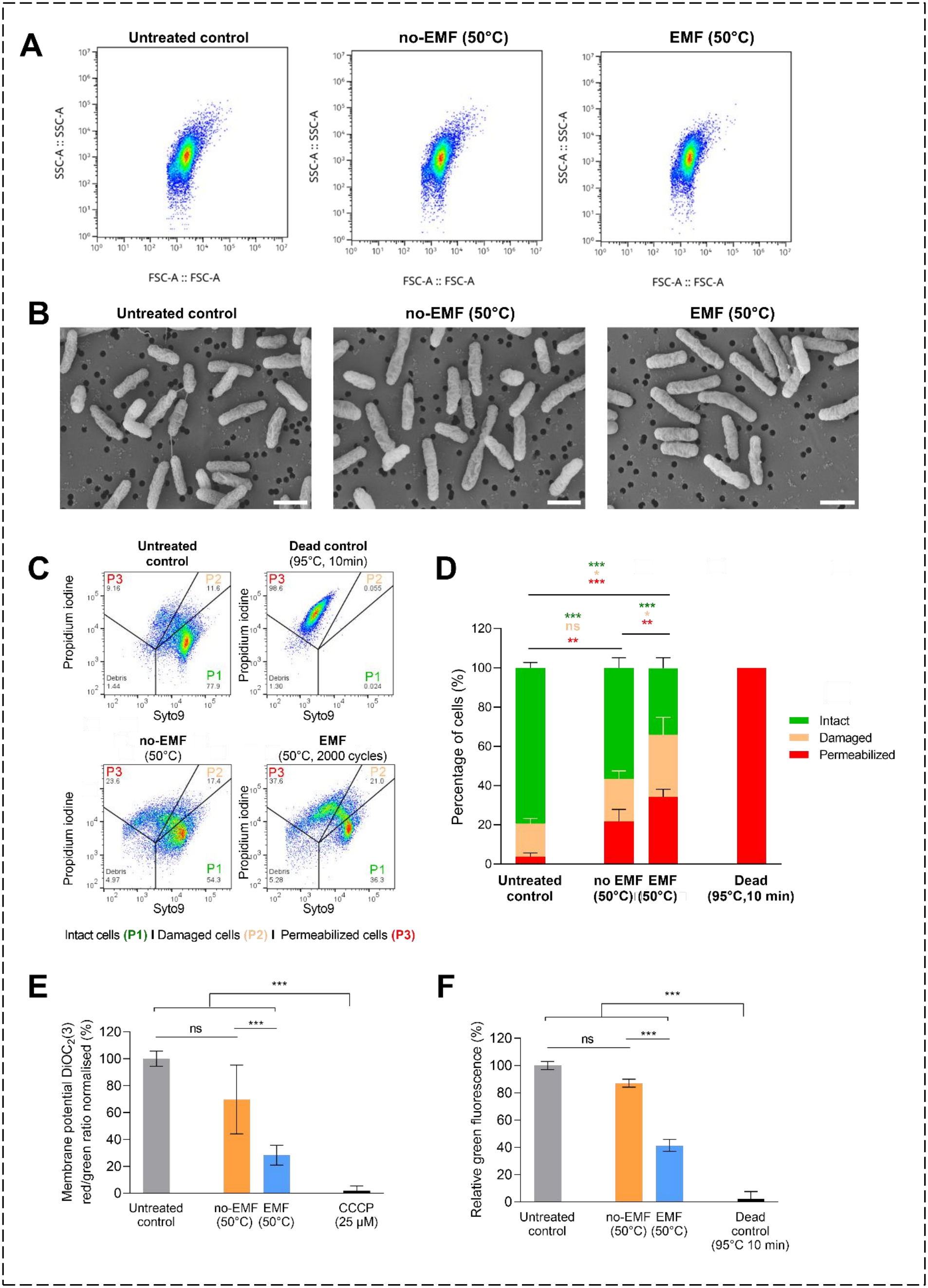
EMF exposure induces a VBNC-like physiological state in *Legionella pneumophila* under dynamic flow. Unless otherwise specified, analyses were performed after circulation at 50 °C for 2000 cycles (4 h 10 min), with or without EMF exposure. (A) Representative flow cytometry pseudocolor plots showing forward scatter (FSC-A) and side scatter (SSC-A) profiles of untreated control and treated bacteria. (B) Representative scanning electron microscopy (SEM) images of bacteria under the same experimental conditions. Scale bars, 500 nm. (C) Representative flow cytometry dot plots illustrating the gating strategy used to assess membrane permeability following SYTO9/propidium iodide staining. Gates were defined using untreated and heat-killed bacteria (95 °C, 10 min), distinguishing membrane-intact (P1), damaged (P2), and permeabilized (P3) cells. (D) Distribution of membrane permeability states expressed as percentages of cells in each subpopulation. (E) Membrane potential assessed using DiOC₂(3) staining. Red/green fluorescence ratios were normalized to untreated controls; CCCP-treated cells (25 µM) were used as depolarized controls. (F) Metabolic activity assessed by esterase-dependent hydrolysis of carboxyfluorescein diacetate (CFDA). Green fluorescence intensities were normalized to untreated controls; heat-killed bacteria were used as negative controls. Data represent means ± SD from three independent experiments. Statistical significance between conditions is indicated as p < 0.05 (*), p < 0.01 (**), p < 0.001 (***), and ns (not significant).

To further investigate the EMF-induced loss of culturability, we next assessed membrane integrity, membrane potential, and esterase activity after 2000 exposure cycles at 50 °C. Membrane integrity was evaluated by flow cytometry using SYTO 9 and PI staining. Based on untreated controls and heat-killed bacteria (95 °C, 10 min), three membrane integrity states were defined: P1, corresponding to membrane intact cells; P2, corresponding to cells with intermediate membrane damage and P3, corresponding to cells with severely compromised membranes (**Figure 2C**). Under untreated conditions (37 °C), the *L. pneumophila* population consisted predominantly of cells with intact membranes (P1, 79%), while 19% and 2% of cells displayed intermediate (P2) and severe (P3) membrane damage, respectively (**Figure 2D**). At 50 °C, circulation without EMF significantly increased the proportion of P3 cells to 20%, while the proportion of P2 cells remained largely unchanged (20%). EMF exposure further increased the proportions of both P3 and P2 cells to 35% and 30%, respectively, with both increases being statistically significant compared with circulation without EMF. Nevertheless, 35% of EMF-exposed cells retained intact membranes despite the complete loss of detectable culturability.

Membrane potential was assessed using the potential-sensitive fluorescent dye DiOC₂(3), with CCCP-treated bacteria serving as depolarized controls (**Figure 2E**). Circulation at 50 °C without EMF resulted in an approximately 30% decrease in DiOC₂(3) fluorescence compared with untreated controls, although this difference was not statistically significant. EMF exposure induced a further significant reduction of approximately 63% compared with circulation without EMF, with fluorescence reaching 25% of untreated control levels. Nevertheless, fluorescence remained above that of CCCP-treated controls, indicating residual membrane polarization.

Metabolic activity was assessed using CFDA, which is converted into a fluorescent product by intracellular esterases, with heat-killed bacteria serving as negative controls (**Figure 2F**). Circulation at 50 °C without EMF resulted in a slight, non-significant decrease in CFDA fluorescence (13%) compared with untreated controls. In contrast, EMF exposure reduced fluorescence to approximately 40% of untreated control levels, corresponding to a 54% decrease relative to circulation without EMF. However, fluorescence remained above that of heat-killed controls, suggesting residual esterase activity in the bacterial population.

Together, these results indicate that EMF-induced loss of culturability is associated with membrane damage and reduced physiological activity, although a fraction of the bacterial population retains membrane integrity and residual metabolic activity. These findings suggest the possible presence of a viable but non-culturable (VBNC) subpopulation, prompting us to investigate whether EMF-exposed bacteria could recover culturability under permissive conditions.

### 3.3. EMF-exposed non-culturable *L. pneumophila* fail to recover culturability or replicate within amoebae

To investigate whether EMF exposure induces a VBNC state in *L. pneumophila*, we first examined the ability of exposed cells to recover culturability following incubation in nutrient-rich medium. Following 2000 cycles at 50 °C, bacterial suspensions exposed to EMF or circulated without EMF were transferred to nutrient-rich liquid medium and incubated at 37 °C with agitation. While bacteria exposed to 50 °C alone progressively resumed growth, those exposed to EMF showed no detectable increase in optical density throughout the incubation period (**Figure 3A**). In addition, aliquots collected at different time points during incubation were plated onto solid medium to assess the recovery of culturability. No colony formation was observed for EMF-exposed bacteria, confirming their inability to resume growth and recover culturability under these conditions (data not shown).

**Figure 3.**
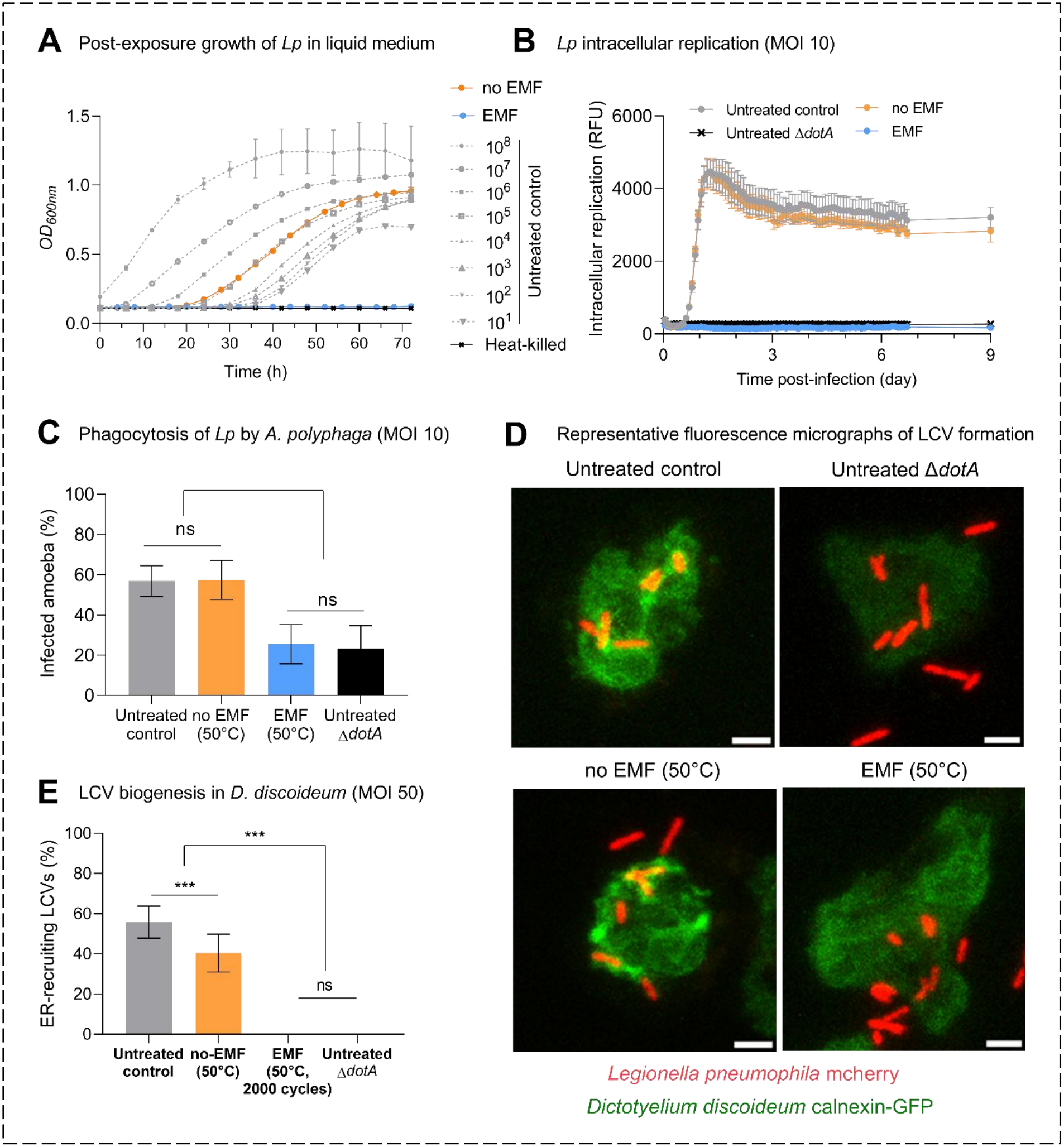
EMF exposure prevents growth recovery and intracellular replication of *Legionella pneumophila* and impairs host cell interactions. (A) Post-exposure growth of *L. pneumophila* following circulation at 50 °C for 2,000 cycles, with or without EMF. Bacteria were transferred to nutrient-rich medium and incubated at 37 °C, and growth was monitored by measuring optical density at 600 nm (OD₆₀₀). Serial dilutions of untreated bacteria (10⁸–10¹ CFU/mL) were included as reference populations, and heat-killed bacteria (95 °C, 10 min) served as a negative control. (B) Intracellular replication of *L. pneumophila* in *Acanthamoeba polyphaga* monitored over 9 days following infection at a MOI of 10 by measuring mCherry fluorescence (RFU). (C) Percentage of infected *A. polyphaga* 30 min post-infection at a MOI of 10, determined by flow cytometry. (D) Representative fluorescence micrographs of mCherry-expressing *L. pneumophila* (red) and *Dictyostelium discoideum* expressing the ER marker calnexin-GFP (green) under the indicated conditions. Scale bars, 2 µm. (E) Quantification of ER-recruiting *Legionella*-containing vacuoles (LCVs) in *D. discoideum* following infection at a MOI of 50, expressed as percentages of total internalized bacteria. Approximately 200 internalized bacteria were scored for ER recruitment per condition in each independent experiment. Data represent means ± SD from three independent experiments. Statistical significance between conditions is indicated as p < 0.05 (*), p < 0.01 (**), p < 0.001 (***), and ns (not significant).

We, then, investigated whether interaction with amoebae could promote the resuscitation of EMF-exposed bacteria. Indeed, although VBNC bacteria are unable to grow on conventional culture media, some VBNC *L. pneumophila* populations have been shown to recover culturability following interaction with amoebae. We, therefore, assessed the ability of EMF-exposed bacteria to replicate intracellularly, using *Acanthamoeba polyphaga* as a host model. Intracellular replication was monitored over 9 days at MOI of 10 using mCherry-expressing bacteria, with the Dot/Icm-defective Δ*dotA* mutant included as a non-replicative control (**Figure 3B**). Bacteria circulated at 50 °C for 2000 cycles in the absence of EMF retained the ability to replicate intracellularly, with kinetics comparable to the untreated control. In contrast, EMF-exposed bacteria showed no detectable intracellular replication throughout the experiment, remaining at baseline levels similar to Δ*dotA*. Consistent with these observations, extracellular CFU increased over time for untreated and temperature-exposed bacteria but remained below the detection limit for EMF-exposed bacteria (**Figure S2**).

### 3.4. EMF-exposed *L. pneumophila* enter amoebae but fail to establish a replication-permissive niche

Because EMF-exposed bacteria failed to replicate intracellularly despite retaining some membrane integrity and residual physiological activity at the population level, we investigated whether this defect could be attributed to impaired host cell entry. Bacterial uptake by *A. polyphaga* was quantified by flow cytometry at an MOI of 10 (**Figure 3C**). Exposure to 50 °C without EMF did not significantly affect bacterial uptake, which remained comparable to untreated controls. In contrast, EMF exposure reduced bacterial uptake by approximately 50% compared with the non-EMF condition. A similar reduction was observed for the Δ*dotA* mutant. Nevertheless, uptake of EMF-exposed bacteria remained detectable, indicating that impaired entry alone could not explain the absence of intracellular replication.

We therefore investigated whether internalized bacteria could establish *Legionella*-containing vacuoles (LCVs), the replication-permissive intracellular niche of *L. pneumophila*. LCV formation was assessed by fluorescence microscopy using *Dictyostelium discoideum* expressing GFP-tagged calnexin, an endoplasmic reticulum marker (**Figure 3D**). Under untreated conditions, approximately 54% of internalized bacteria were associated with calnexin-positive compartments. Bacteria exposed to 50 °C without EMF retained the ability to establish these compartments, with approximately 40% of internalized bacteria associated with calnexin-positive membranes, consistent with their preserved intracellular replication capacity. In contrast, EMF-exposed bacteria showed no detectable association with calnexin-positive compartments, displaying a phenotype similar to that of the Δ*dotA* mutant (**Figure 3E**).

Together, these findings indicate that EMF-exposed *L. pneumophila* fail to recover culturability or replicate within amoebae. Although bacterial uptake is partially preserved, internalized EMF-exposed cells fail to establish detectable calnexin-positive LCVs, suggesting a loss of functional capacities following host cell entry.

### 3.5. EMF exposure alters HU-associated nucleoid organization in *Legionella pneumophila*

The inability of EMF-exposed bacteria to regain culturability under permissive conditions, together with the alterations in membrane integrity and physiological activity, prompted us to investigate whether EMF could also affect intracellular organization, despite the absence of major morphological changes. We thus focused on the bacterial nucleoid, whose organization is essential for fundamental cellular processes, including DNA replication and transcription. To assess nucleoid organization, we used a chromosomally encoded HU-sfGFP reporter. HU is a highly conserved and abundant nucleoid-associated protein (NAP) that binds DNA and contributes to chromosome organization and gene regulation (Remesh *et al*., 2020). Its close association with DNA makes HU-sfGFP a useful reporter for visualizing nucleoid organization and monitoring changes in its spatial distribution (Thompson *et al*., 2022).

Following circulation at 50 °C for 2,000 cycles, HU-sfGFP formed clearly defined intracellular foci in cells circulated without EMF, while EMF-exposed cells exhibited a more diffuse HU-sfGFP distribution, with fewer or no clearly defined foci (**Figure 4A**). Quantitative analysis showed that the percentage of cells containing HU-sfGFP foci decreased significantly from 54% in the absence of EMF to 13.4% following EMF exposure (**Figure 4B**).

**Figure 4.**
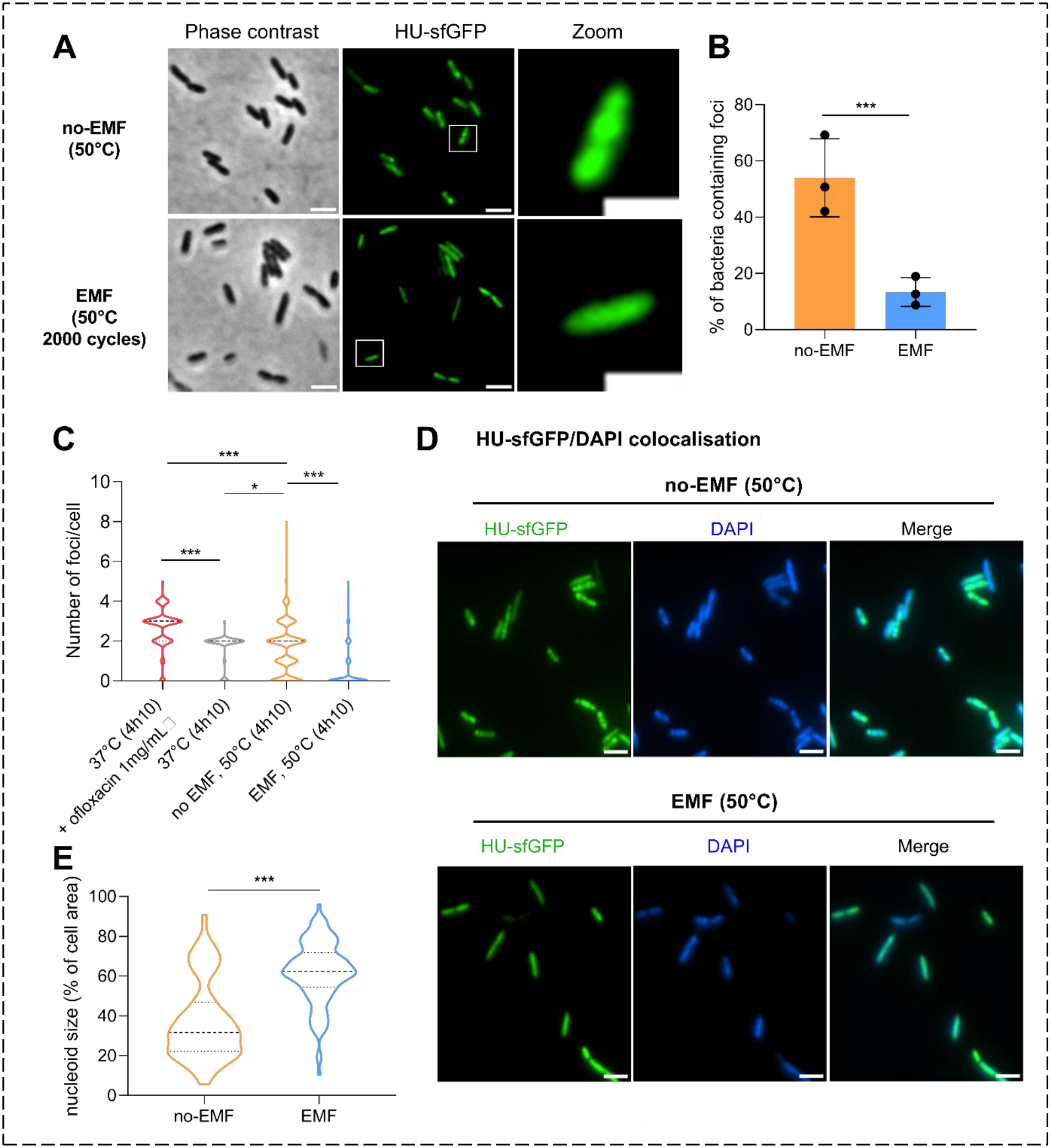
EMF exposure alters the intracellular distribution of HU-sfGFP in *Legionella pneumophila*. (A) Representative phase-contrast and fluorescence micrographs of *L. pneumophila* expressing HU-sfGFP after circulation at 50 °C for 2000 cycles in the absence (no-EMF) or presence of EMF. White boxes indicate regions shown at higher magnification. Scale bars, 2 µm. The percentage of bacteria containing HU-sfGFP foci is shown on the right. Approximately 500 bacteria were analysed per condition in each independent experiment. Data represent means ± SD from three independent experiments, with individual dots representing biological replicates. (B) Quantification of the number of HU-sfGFP foci per cell under the indicated experimental conditions. (C) Representative fluorescence micrographs showing the localization of HU-sfGFP (green) relative to DAPI-stained nucleoids (blue). Scale bars, 2 µm. (D) Quantification of nucleoid size, expressed as the percentage of the total cell area occupied by the HU-sfGFP signal. Violin plots show the distribution of individual bacterial values, with dashed lines indicating the median and dotted lines indicating the quartiles. Statistical significance between conditions is indicated as p < 0.05 (*), p < 0.01 (**) and p < 0.001 (***).

To further characterize these changes in HU-sfGFP organization, we next quantified the number of HU-sfGFP foci per cell under different experimental conditions. Under static conditions, incubation of *L. pneumophila* at 50 °C for 4 h and 10 min increased the number of HU-sfGFP foci per cell compared with incubation at 37 °C, indicating a temperature-dependent change in HU-sfGFP organization. Treatment with ofloxacin, which inhibits DNA gyrase and alters DNA topology (Cayron *et al*., 2024), further increased the number of HU-sfGFP foci, supporting the use of this reporter to monitor changes in nucleoid organization. In contrast, the mean number of HU-sfGFP foci per cell decreased significantly from 1.56 without EMF to 0.40 following EMF exposure (**Figure 4C**).

The disappearance of discrete HU-sfGFP foci following EMF exposure could reflect either a decrease in DNA compaction or a redistribution of HU-sfGFP within the cell. To investigate these possibilities, we first stained bacterial DNA with DAPI. Overlay of the DAPI and HU-sfGFP fluorescence signals revealed that HU-sfGFP remained associated with DNA-containing regions under both conditions (**Figure 4D**), supporting its use as a marker of nucleoid organization.

To assess nucleoid compaction more quantitatively, we measured the proportion of the cellular area occupied by the nucleoid signal. This analysis revealed an increase in the relative nucleoid area following EMF exposure (62% versus 37% in non-exposed bacteria; **Figure 4E**), suggesting a spatial expansion of the nucleoid. Importantly, this increase was not associated with changes in cell dimensions, as no significant differences in cell length or width were detected between EMF-exposed and non-exposed bacteria (**Figure S3A**). Moreover, total HU-sfGFP fluorescence intensity per cell did not differ significantly between conditions (**Figure S3B**), indicating that the altered fluorescence pattern was not attributable to a decrease in overall reporter abundance.

Together, these findings suggest that EMF exposure alters nucleoid organization by promoting its spatial expansion.

3.6. EMF exposure markedly compromises RNA integrity in *L. pneumophila*

We next investigated whether EMF exposure could affect other essential cellular components by examining total RNA content and integrity. As ribosomal RNAs constitute the major fraction of bacterial total RNA, the integrity of the RNA was assessed by monitoring the 23S, 16S and 5S rRNA bands following agarose gel electrophoresis. Total RNA was extracted from equal volumes of *L. pneumophila* suspensions collected before and after circulation at 50 °C, with or without EMF. Bacterial cell numbers were comparable across conditions, consistent with our previous observations showing no detectable cell lysis or major morphological alterations.

Agarose gel electrophoresis revealed prominent 23S, 16S and 5S rRNA bands in the initial population (**Figure 5A**). Following circulation at 50 °C without EMF, these bands decreased in intensity but remained clearly defined. In contrast, EMF exposure resulted in a marked loss of the 23S and 16S rRNA bands, accompanied by the accumulation of lower-molecular-weight RNA species. Relative to the initial population, the 23S rRNA band intensity decreased to 48.9% following circulation at 50 °C without EMF and to 5.5% following EMF exposure. Similarly, the 16S rRNA band intensity decreased to 63.6% and 9.2%, respectively (**Figure 5B**). To determine whether this marked loss of intact rRNA bands reflected a decrease in total RNA abundance, we quantified the total RNA recovered from equal volumes of bacterial suspensions. Total RNA content decreased by approximately 48% following circulation at 50 °C, with no additional reduction observed in EMF-exposed populations compared with the corresponding non-EMF controls (**Figure 5C**). These findings indicate that the near-disappearance of the 23S and 16S rRNA bands following EMF exposure cannot be explained by a further decrease in total RNA abundance, but instead suggests a marked alteration in RNA integrity.

**Figure 5.**
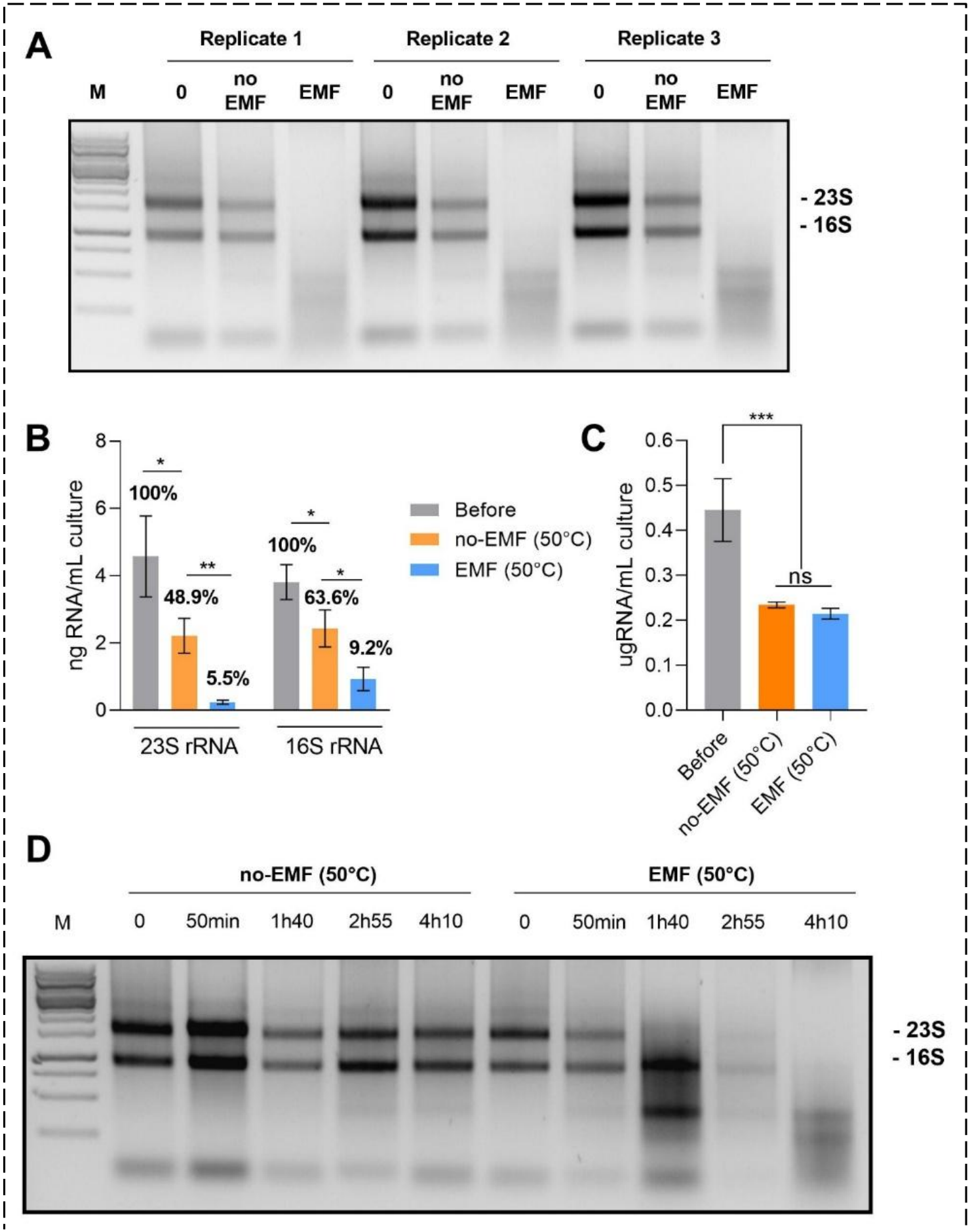
EMF exposure is associated with reduced ribosomal RNA levels in *Legionella pneumophila* following circulation at 50 °C. (A) Total RNA extracted before circulation (0) and after circulation in mineral water at 50 °C for 2000 cycles (4 h 10 min), with or without EMF, was separated on a 1% agarose gel and stained with ethidium bromide. Three independent biological replicates are shown. M, double-stranded DNA size marker. (B) Levels of 23S and 16S rRNA estimated from gel band intensities and expressed as ng RNA/mL culture. Percentages indicate levels relative to the initial condition, set to 100%. (C) Total RNA recovered from equal culture volumes before and after circulation, expressed as µg RNA/mL culture. (D) Representative agarose gel showing total RNA extracted before circulation (0) and after 50 min, 1 h 40 min, 2 h 55 min, and 4 h 10 min of circulation at 50 °C, with or without EMF. Quantitative data represent means ± SD from three independent experiments. Statistical significance between conditions is indicated as p < 0.05 (*), p < 0.01 (**), p < 0.001 (***), and ns (not significant).

To examine the kinetics of these changes, RNA was extracted from equal volumes of bacterial suspensions collected at 0, 50 min, 1h40 min, 2h55 min, and 4h10 min during circulation at 50 °C, with or without EMF (**Figure 5D**). In the absence of EMF, the 23S, 16S and 5S rRNA bands progressively decreased in intensity but remained distinguishable throughout the experiment. By contrast, EMF exposure led to a more pronounced and progressive loss of these bands, accompanied by the appearance and accumulation of lower-molecular-weight RNA species.

Together, these results indicate that EMF exposure markedly compromises RNA integrity, as reflected by the progressive loss of intact 23S, 16S and 5S rRNA and the accumulation of lower-molecular-weight RNA species, without causing a further decrease in total RNA content.

## 4. Discussion

Electromagnetic water-treatment devices have been used for decades for scale control and water conditioning (Baker & Judd, 1996; Chibowski & Szcześ, 2018) and are marketed as tools for limiting biofouling and microbial contamination in engineered water systems (Piyadasa *et al*., 2016, 2017). However, their microbiological efficacy remains a matter of debate, as several studies have reported contrasting effects. While some studies have reported stimulatory effects, others have observed partial inhibition on bacterial growth (Piyadasa *et al*., 2016, 2018; Rodriguez Justo *et al*., 2006). Reduction in biofilm biomass, as well as alterations in microbial community composition have also been reported (Foster *et al*., 2025; Mercier *et al*., 2016; Merlin *et al*., 2015; Xiao *et al*., 2020). Furthermore, whether these effects arise from direct exposure of bacterial cells to the applied fields or from treatment-induced changes in the physicochemical properties of water remains largely unresolved (Foster *et al*., 2025; Xiao *et al*., 2020). Despite these uncertainties, some manufacturers promote EMF water treatment as a complementary approach to *Legionella* control (Piyadasa *et al*., 2016), although no controlled laboratory study has specifically investigated the effects of such devices on this bacterium.

Here, we provide the first experimental evidence that exposure to an electromagnetic water treatment device affects the culturability and the physiology of *L. pneumophila*. Using a laboratory recirculation system representative of domestic hot-water return loops, we show that the effects of EMF exposure on *L. pneumophila* culturability depend on temperature, hydrodynamic conditions, and the number of successive passages through the electromagnetic field. The influence of temperature was particularly pronounced. Although a reduction in culturability was already observed after 2 000 circulation cycles at 37 °C, a temperature permissive for *L. pneumophila* growth, a much greater reduction was observed after the same number of cycles at 50 °C and 55 °C. Thus, at temperatures commonly encountered in hot-water systems (Van Kenhove *et al*., 2019), EMF exposure markedly accelerated the loss of bacterial culturability compared with thermal treatment alone.

Our results also highlight the importance of the mode of EMF exposure. A progressive loss of *L. pneumophila* culturability was observed following repeated exposure under dynamic flow conditions but not during continuous exposure. The importance of hydrodynamic conditions and exposure modalities is consistent with previous observations showing that bacterial responses to EMF can shift from growth stimulation to inhibition depending on water flow rate and treatment duration (Piyadasa *et al*., 2018; Rodriguez Justo *et al*., 2006). Our findings also highlight the cumulative effects of successive passages through the electromagnetic field under recirculation conditions. In addition to these environmental and treatment-related parameters, the initial physiological state of bacteria may also influence their susceptibility to EMF, as previously demonstrated for bacteria subjected to sublethal stress (Mittenzwey *et al*., 1996; Piyadasa *et al*., 2016).

Beyond its effects on bacterial culturability, a critical question is whether EMF exposure compromises bacterial viability and biological functions. The loss of *L. pneumophila* culturability induced by EMF exposure at 50 °C was not accompanied by a concomitant loss of all markers associated with viability. Indeed, membrane integrity, residual membrane potential, and esterase activity were retained in subsets of the non-culturable population, while SEM analysis revealed no obvious alterations in overall cell morphology or envelope structure. Similar discrepancies between culturability and viability indicators have been reported for VBNC populations of *L. pneumophila* generated under starvation, heat treatment, UV irradiation, and chemical disinfection (Al-Bana *et al*., 2014; Cervero-Aragó *et al*., 2019; Epalle *et al*., 2015; García *et al*., 2007; Grossi *et al*., 2018; Kirschner, 2016; Schrammel *et al*., 2018; Steinert *et al*., 1997). Our observations are therefore consistent with the induction of a VBNC state in at least a fraction of the EMF-exposed population rather than widespread cellular destruction.

However, the persistence of viability-associated markers does not necessarily imply that non-culturable bacteria retain the ability to resume growth or to infect host cells. Previous studies have shown that VBNC populations of *L. pneumophila* are physiologically and functionally heterogeneous, with their ability to recover culturability or retain infectivity depending on the conditions under which the non-culturable state was induced (Al-Bana *et al*., 2014; Cervero-Aragó *et al*., 2019; Dietersdorfer *et al*., 2018; Ducret *et al*., 2014; Epalle *et al*., 2015; García *et al*., 2007; Grossi *et al*., 2018; Schmid & Hilbi, 2025; Steinert *et al*., 1997). Such variability has been observed even among VBNC populations generated under relatively similar thermal conditions (55°C and 60 °C), with Cervero-Aragó et al. (2019) and Schmid and Hilbi (2025) reporting contrasting outcomes regarding intracellular infection. While the former observed residual infectivity, the latter reported impaired LCV formation and intracellular replication associated with inactivation of the Icm/Dot secretion system. These discrepancies may reflect differences in strain-specific susceptibility to thermal stress and in the initial physiological state of the bacteria. Under our experimental conditions, bacteria subjected to thermal treatment alone at 50 °C retained the ability to enter amoebae, establish calnexin-positive LCVs, and replicate intracellularly. In contrast, when thermal treatment was combined with EMF exposure, bacteria exhibited a phenotype similar to that described by Schmid & Hilbi (2025) for heat-induced VBNC populations. Although EMF-exposed bacteria retained some ability to enter amoebae, internalized bacteria failed to establish calnexin-positive LCVs, indicating that the loss of intracellular replication could not be attributed solely to reduced bacterial uptake. Together, these observations indicate that EMF exposure profoundly alters the physiology of *L. pneumophila*, likely reflecting substantial cellular and molecular alterations beyond those induced by thermal stress alone.

One of the most striking changes observed at the intracellular level concerned the spatial organization of the bacterial nucleoid. Using HU-sfGFP as a reporter of nucleoid organization, we found that thermal stress at 50 °C promoted the formation of discrete fluorescent foci, whereas combined thermal stress and EMF exposure resulted in a markedly more diffuse HU-sfGFP distribution. Importantly, these changes occurred without a detectable reduction in overall HU-sfGFP fluorescence intensity, suggesting that EMF exposure profoundly alters the spatial organization of the bacterial nucleoid. Remodeling of nucleoid architecture is increasingly recognized as a component of bacterial adaptation to environmental stress, contributing both to the protection of genomic DNA and to the regulation of gene expression (Remesh *et al*., 2020; A. M. Walker *et al*., 2025). For instance, thermal stress has been shown to induce major changes in chromosome organization in *E. coli*, including increased global chromosome compaction and alterations in transcriptional profiles (X.-T. Wang & Ma, 2024). Antibiotic exposure can also lead to extensive nucleoid remodeling, with either chromosome compaction or expansion depending on the cellular processes targeted and the duration of treatment (Bakshi *et al*., 2014; Cayron *et al*., 2024; Spahn *et al*., 2025). These observations highlight the dynamic nature of bacterial chromosome organization and its intimate relationship with fundamental cellular processes, including transcription and translation. Whether the changes in nucleoid organization observed following EMF exposure represent an adaptive response to stress or reflect a disruption of chromosome homeostasis remains unclear. Further investigation of DNA topology, replication, and transcriptional activity would help elucidate the functional consequences of these alterations.

Beyond its effects on nucleoid organization, EMF exposure also profoundly affected ribosomal RNA integrity. Whereas thermal treatment alone at 50 °C resulted in a gradual and relatively limited degradation of rRNA, EMF exposure led to much more extensive degradation, as evidenced by the near-disappearance of the 16S and 23S rRNA bands and the accumulation of lower-molecular-weight RNA fragments. These observations reveal a major alteration of rRNA integrity beyond that observed following thermal treatment alone. As early as 1986, Davis et al. (1986) proposed that ribosome degradation during bacterial starvation may act as a double-edged sword: while initially contributing to cellular adaptation, excessive ribosome loss may ultimately compromise the ability of bacteria to restore protein synthesis and resume growth. Subsequent studies have provided further insights into the mechanisms governing ribosome homeostasis during stress, highlighting two distinct strategies: ribosome degradation and ribosome hibernation (Basturea *et al*., 2011; Deutscher, 2003; Fessler *et al*., 2020; Hamouche *et al*., 2021; Prossliner *et al*., 2018; Zundel *et al*., 2009). While the former allows the recycling of cellular components, the latter involves the binding of specialized proteins, known as ribosome hibernation factors, which reversibly inhibit ribosomal activity and protect ribosomes from degradation. This mechanism allows bacteria to reduce the energetic cost of protein synthesis during stress while maintaining a pool of functional ribosomes that can be rapidly reactivated when favorable conditions are restored (Karari Njenga & Koch, 2026; Prossliner *et al*., 2018) The balance between ribosome degradation and preservation thus appears to be a critical determinant of bacterial recovery from stress. Although ribosome dynamics during stress remain poorly documented in *L. pneumophila*, Yamamoto *et al*. (1996) reported a progressive loss of 23S, 16S, and 5S rRNA as bacteria entered a non-culturable state during starvation. More recently, Schmid *et al*. (2026) demonstrated the importance of ribosome hibernation for survival during prolonged starvation, efficient regrowth, and intracellular replication in *L. pneumophila*. These findings provide further support for the importance of maintaining ribosome integrity and functionality during stress adaptation and recovery in this bacterial species. In this context, the extensive rRNA degradation we observed in EMF-exposed bacteria, may compromise their ability to restore the translational capacity required for growth and intracellular replication, potentially accounting, at least in part, for their inability to recover under favorable conditions. Whether EMF exposure stimulates rRNA degradation, interferes with ribosome preservation, or affects ribosome homeostasis through other mechanisms remains to be determined.

Finally, the consequences of rRNA degradation may extend beyond its impact on protein synthesis. Indeed, ribosomes assembled into polysomes contribute to nucleoid compaction through excluded-volume effects arising from their spatial segregation from chromosomal DNA (Bakshi *et al*., 2014; Chang *et al*., 2024; Papagiannakis *et al*., 2025). The extensive rRNA degradation, observed following EMF exposure, could therefore reduce the pool of intact ribosomes and polysomes, thereby altering the physical constraints imposed on the chromosome and favoring nucleoid decompaction. Whether the altered nucleoid organization observed in EMF-exposed bacteria, reflects, at least in part, such a mechanism, remains to be determined.

In conclusion, this study provides the first direct experimental evidence that electromagnetic water treatment profoundly alters the physiology of *L. pneumophila* under conditions relevant to domestic hot-water systems. Beyond accelerating the loss of culturability, combined thermal stress and EMF exposure induced a non-culturable state characterized by residual physiological activity but impaired recovery, LCV formation, and intracellular replication. These functional alterations were accompanied by profound changes in intracellular organization and macromolecular integrity, as evidenced by altered nucleoid architecture and extensive rRNA degradation. Together, these findings provide new insights into the biological effects of electromagnetic fields on bacteria and open new avenues for investigating the cellular and molecular mechanisms underlying these effects. Importantly, they also address key questions surrounding the use of electromagnetic water-treatment devices for microbial control, particularly whether the loss of culturability reflects a genuine impairment of biological functions involved in bacterial persistence and proliferation. By demonstrating that EMF exposure compromises the ability of *L. pneumophila* to resume growth and establish a replicative niche within amoebal hosts, suggesting that the affected bacteria are mostly likely dying. The influence of temperature and repeated EMF exposure on bacterial culturability also provides a basis for optimizing treatment conditions in hot-water recirculation systems. Further investigation of these effects on biofilm-associated and amoeba-associated *L. pneumophila* will be essential to extend these findings to operational water systems. Our study thus provides a scientific basis for the further evaluation of electromagnetic water treatment as a complementary, non-chemical strategy for controlling *L. pneumophila* in engineered hot-water systems.

## Supporting informations

Oligonucleotides used in this study (Table S1) and supplementary experimental data on the effects of electromagnetic field exposure on *Legionella pneumophila* (Figures S1-S3) (PDF).

## Supporting information

Supplementary informations

## Acknowledgments

We thanks Christian Lesterlin for providing access to microscopy equipment, the Centre Technologique des Microstructures (CTµ) for technical assistance, and the MAPIEM laboratory for providing experimental equipment.

## For Table of Contents Only

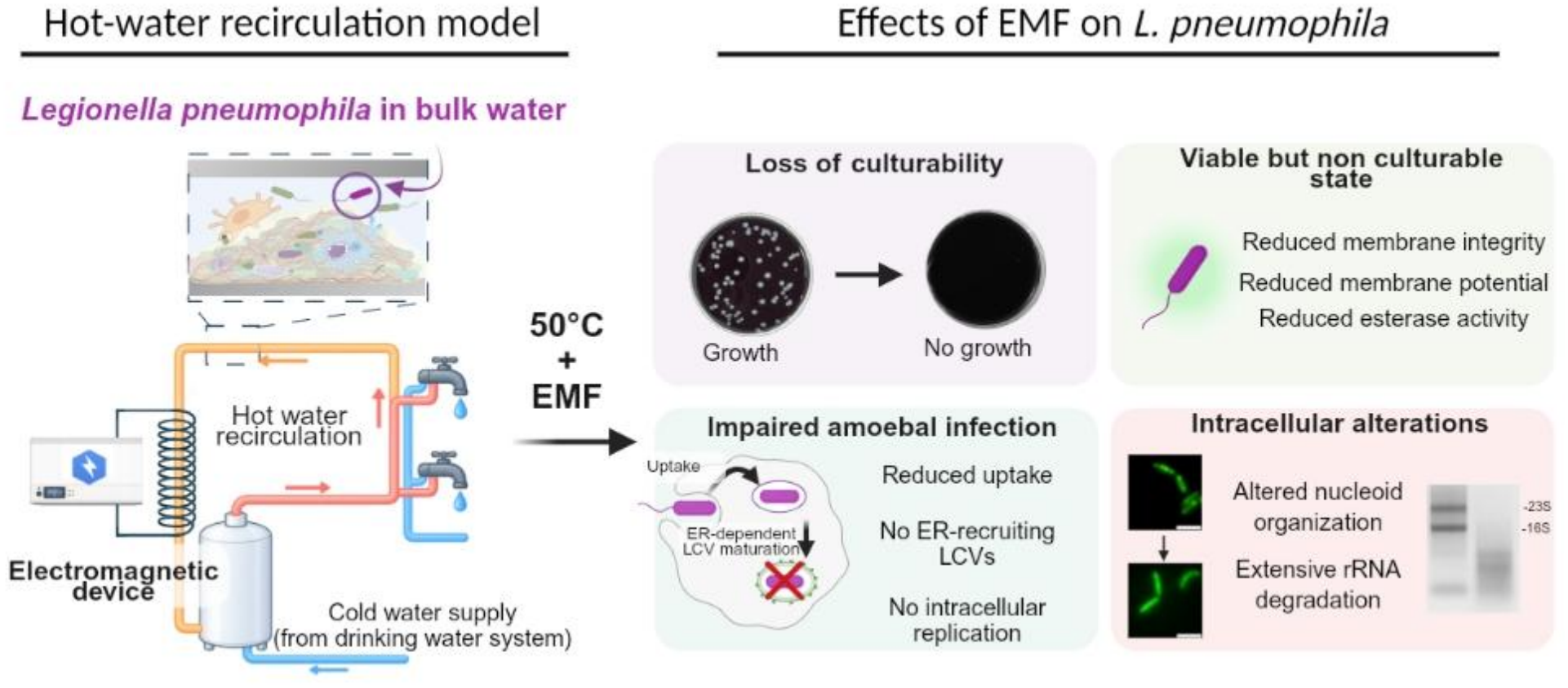

