## Supplementary informations for "Electromagnetic field exposure accelerates the loss of *Legionella pneumophila* culturability and alters cellular physiology during hot-water recirculation"

***Corresponding authors (elisabeth.kay@univ-lyon1.fr; maelle.molmeret@univ-tln.fr)**

**Table S1. Oligonucleotides used in this study.**

| Primers | Sequence (5′–3′) | Description |
| --- | --- | --- |
| PLP387 | ggaagagccaacaaatatac | Amplification of the *hubB* gene and its native promoter and of the linker-sfGFP fragment |
| PLP388 | ccgccgcttcgccgccgctgccgcgagcttgttgtaccgcttctttcagg | Amplification of the *hubB* gene and its native promoter |
| PLP389 | cgcggcagcggcggcgaagcggcgg | Amplification of the linker-sfGFP fragment from pASG5 |
| PLP390 | ttatttgtagagctcatccatg | Amplification of the *hubB* gene and its native promoter and of the linker-sfGFP fragment |
| PLP391 | CCAGGTTGTATATTTGTTGGCTCTTCCcgattaaaaatggcgcgctcg | Amplification of the upstream chromosomal flanking region |
| PLP392 | CACGGCATGGATGAGCTCTACAAATAAgtctattccggctctttccc | Amplification of the downstream chromosomal flanking region |
| MazFCass-F | CGACTCACTATAGGGCGAATTGGGCCGCTTTCCAG<br>TCGGGAAACCTG | Amplification of the kan-mazF cassette from the pGEM-kan-mazF plasmid |
| MazFCass-R | CATATGCCACCGACCCGAGCAAACCCGAAGAAGTT<br>GTCCATATTGGCCAC | Amplification of the kan-mazF cassette from the pGEM-kan-mazF plasmid |
| P1-int | caatatcatcaatcaagtac | Amplification of DNA fragments for chromosomal integration of the *kan-mazF* cassette and the HU-sfGFP construct downstream of *lppt32* |
| P4-int | ggatgaacgtttaaacagct | Chromosomal integration of the *mazF-kan* cassette and the HU-sfGFP construct downstream of *lppt32* |

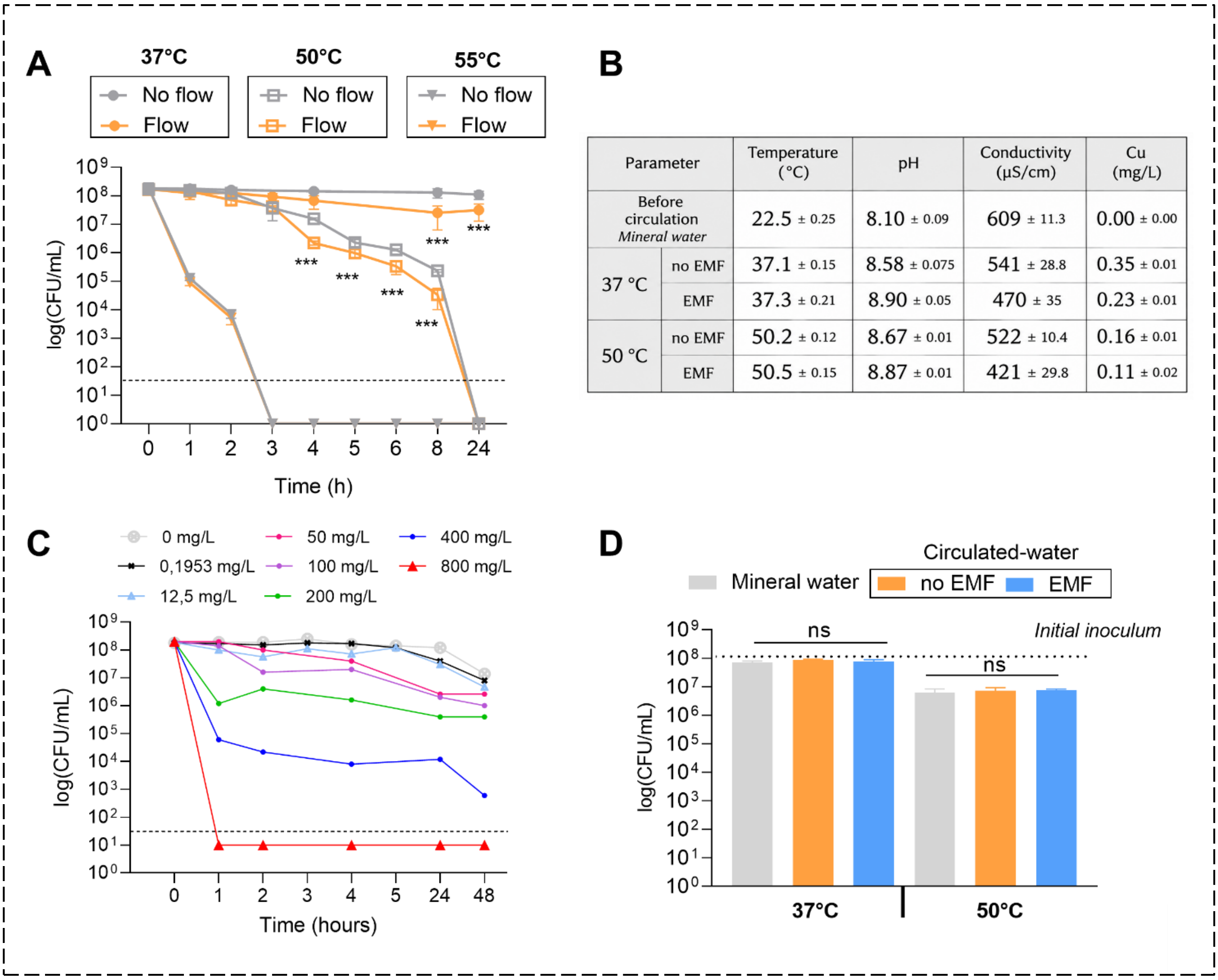



**B**

| Parameter | | Temperature (°C) | pH | Conductivity (µS/cm) | Cu (mg/L) |
|---|---|---|---|---|---|
| Before circulation *Mineral water* | | 22.5 ± 0.25 | 8.10 ± 0.09 | 609 ± 11.3 | 0.00 ± 0.00 |
| 37 °C | no EMF | 37.1 ± 0.15 | 8.58 ± 0.075 | 541 ± 28.8 | 0.35 ± 0.01 |
| | EMF | 37.3 ± 0.21 | 8.90 ± 0.05 | 470 ± 35 | 0.23 ± 0.01 |
| 50 °C | no EMF | 50.2 ± 0.12 | 8.67 ± 0.01 | 522 ± 10.4 | 0.16 ± 0.01 |
| | EMF | 50.5 ± 0.15 | 8.87 ± 0.01 | 421 ± 29.8 | 0.11 ± 0.02 |

**Figure S1**. **Control experiments assessing the effects of water recirculation, water physicochemical properties, copper exposure, and water pre-conditioning.**

(A) *L. pneumophila* cultivability under static incubation outside the experimental loop (no flow) or continuous circulation within the loop (flow, 0.5 m/s) in the absence of EMF at 37 °C, 50 °C, and 55 °C.

(B) Physicochemical properties of mineral water before and after recirculation at 37 °C or 50 °C, with or without EMF (2000 cycles, 4 h 10 min).

(C) *L. pneumophila* susceptibility to copper. Bacterial suspensions (~$10^8$ CFU/mL) were incubated at 37 °C in filtered mineral water supplemented with $CuSO_4$ (0-800 mg/L), and cultivability was monitored over 24 h. The dashed line indicates the limit of detection.

(D) Effect of water pre-conditioning on *L. pneumophila* cultivability. Mineral water was circulated at 0.5 m/s with or without EMF for 4 h 10 min (2000 cycles). Bacteria (~$10^8$ CFU/mL) were then incubated under static conditions in pre-conditioned or fresh mineral water for 4 h 10 min at 37 °C or 50 °C. The dotted line indicates the initial inoculum. Cultivability was determined by CFU enumeration. Data represent means ± SD from three independent experiments. Statistical significance between conditions is indicated as $p < 0.05$ (*), $p < 0.01$ (**), $p < 0.001$ (***), and ns (not significant).

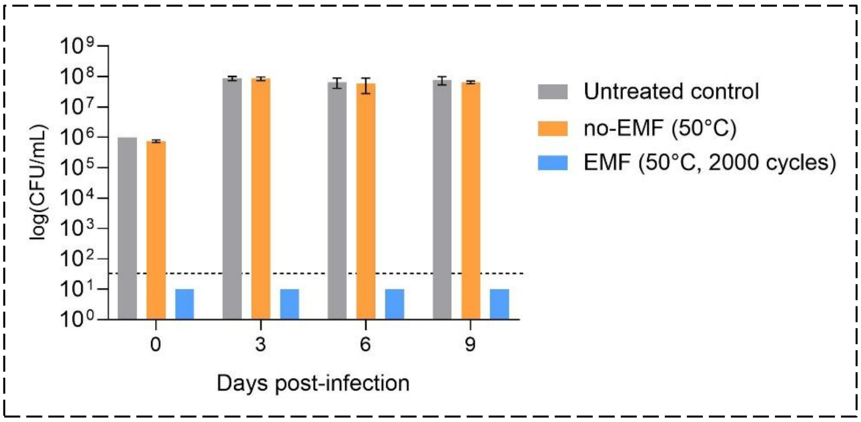


**Figure S2. Culturability of *Legionella pneumophila* following infection of *Acanthamoeba polyphaga*.** Extracellular bacteria were quantified by CFU enumeration at the indicated time points following infection at a MOI of 10. Untreated bacteria, bacteria circulated at 50 °C for 2000 cycles with or without EMF were compared. The dashed line indicates the limit of detection. Data represent means ± SD from three independent experiments.

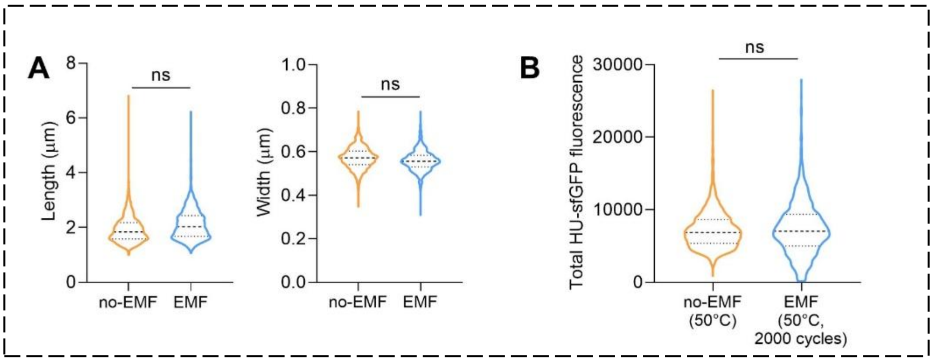


**Figure S3. Assessment of bacterial morphology and fluorescence intensity following EMF exposure**. (A) Quantification of bacterial length and width after circulation at 50 °C for 2000 cycles, with or without EMF.

(B) Total HU-sfGFP fluorescence intensity per bacterium under the same conditions. Violin plots show the distribution of individual bacterial values, with dashed and dotted lines indicating the median and quartiles, respectively.

Data represent means ± SD from three independent experiments. Statistical significance between conditions is indicated as $p < 0.05$ (*), $p < 0.01$ (**), $p < 0.001$ (***), and ns (not significant).
